# Human pancreatic cancer-derived stromal cells as a mechanical cause of tumor interpatient heterogeneity

**DOI:** 10.64898/2026.12.30.777566

**Authors:** Ivana Acimovic, Adela Cengelová, Matěj Přikryl, Lukáš Jan, Jarmila Navrátilová, Šimon Vrana, Jan Přibyl, Michal Eid, Jakub Vlažný, Petr Moravčík, Jan Hlavsa, Vladimír Procházka, Zdeněk Kala, Petr Vaňhara

## Abstract

Development of new diagnostic approaches and patient-specific systems for *in vitro* disease modeling is of great interest in the current era of precision medicine. Such a need is strongly reflected in the case of difficult-to-detect, invasive diseases, such as pancreatic cancer (PC). PC is one of the leading cancer-related causes of death in Westen world with pancreatic ductal adenocarcinoma (PDAC) as a predominant form. A hallmark of PDAC is its stiff, desmoplastic stroma, largely built by stromal cells (SCs) depositing extracellular matrix (ECM) proteins such as collagen I, which in turn acts as a physical barrier to cancer cells (CCs). In the current work, we focused on the utilization of primary SCs derived from tumors of patients diagnosed with PC. To assess the extent to which SCs from individual PC patients constrain CCs, and to capture interpatient differences, we co-cultured primary SCs derived from resected pancreatic tumors with established CC lines exhibiting mesenchymal- or epithelial-like phenotypes in both two- and three-dimensional (2D and 3D, respectively) *in vitro* models. We characterized both cellular compartments of our models by atomic force microscopy (AFM) and a collagen invasion assay. We showed that, in addition to the pronounced effect of the CC phenotype (mesenchymal *versus* epithelial), patient-derived SCs have distinct capacities to retain CCs, which was predominantly seen in the 2D setup. Interactions between SCs and CCs contributed substantially to the stiffening of our 3D spheroid model.

## Introduction

Pancreatic cancer (PC) is the third leading cause of cancer-related death in the Western world [1]. Most PCs originate in the exocrine pancreas, and pancreatic ductal adenocarcinoma (PDAC) is the predominant subtype, comprising approximately 90% of all cases. The 5-year survival rate is only ∼ 13%. Pancreatic adenosquamous carcinoma (PASC) is a rare subtype of exocrine PC closely related to PDAC, but it tends to behave more aggressively and has an even lower survival rate than PDAC [2]. The low survival rate of PCs stems from several limiting factors, including a lack of early diagnostic markers. As a result, patients are often diagnosed late, when tumor resection is an option for only 15%–20% of cases. At these advanced stages, metastatic dissemination occurs rapidly. Additionally, the currently available chemotherapeutics are insufficient. Understanding the biology of disease, with underlying cellular targets and molecular pathways, can increase the possibilities for development of new curing strategies [3–5].

PDAC cell lines have been used as the main source for *in vitro* modeling of the cancer cell (CC) compartment of the complex tumor microenvironment [6–8]. These cells are well-characterized and carry the most common PDAC-linked mutations. However, in the recent years, the other cellular constituents of PDAC, such as stromal cells (SCs), immune and endothelial cells, have gained more attention. The importance of SCs, such as activated pancreatic stellate cells (PSCs) that differentiate into cancer-associated fibroblasts (CAFs), is reflected in their generation of the stiff, desmoplastic stroma, the hallmark of PDAC [9]. CAFs are considered as the main producers of the extracellular matrix (ECM) components such as collagen I. Tumor microenvironment is highly immunosuppressive in part due to the CAFs that promote desmoplastic barrier for infiltration of immune cells [10]. Desmoplastic stroma is also considered as a barrier for delivery of chemotherapeutics [11]. Thus, the design of the new therapeutic strategies must take into account, besides the CCs, also CAFs and their interactions. Targeting the SCs in PDAC has shown opposing effects – in one instance it improved a therapeutic efficiency [12], in other, made the tumors more invasive [13]. Thus, there is still a need to gain deeper knowledge in involvement of stroma environment in PDAC pathobiology. One of approaches for possible investigation of cell-cell interactions in PC is development of *in vitro* disease models [14]. Preclinical models include well-characterized cell lines, murine models, patient-derived xenografts, and, recently, 3D *in vitro* spheroids and organoids.

Single cell RNA sequencing data revealed a heterogeneity of SCs in primary and metastatic PDAC [15] as well as distinct fibroblast clusters in PDAC and normal pancreatic tissue and stratification of patients into high-risk and low-risk groups [16]. Other techniques, such as mass spectrometry and recently developed immunohistochemical tool, also pointed out to the differences in tumor matrisome of normal and tumor pancreatic samples and the interpatient heterogeneity [17,18]. While these recent works are focused on dissection of molecular signatures of individual PDAC patients, the methods that would employ the samples that take into account the spatial organization, especially the 3D structures and cellular interactions, are less present. In majority of cases, available 3D *in vitro* models are focused on PDAC cell lines, while those that include the SCs mainly utilize the commercially available human PSCs [19–22] or immortalized human and mouse PSCs [23]. However, this approach overlooks the interpatient variability coming from the individual patient specific SCs. PDAC patient-derived organoids were also utilized more for identification of distinct cell states shared across patients and for the molecular dissection of the interpatient differences [24,25] rather than the spatial and mechano-physical role of SCs in PDAC biopathology. Some of the works using mouse CAFs showed role of CAFs in actively compressing the CCs and not just being a passive barrier [26]. Production of collagen and stiffening of PDAC stroma is mainly attributed to CAFs. This stiffening is happening at a local scale within the tumors. An increase in stiffness can be observed from healthy pancreas through pancreatic intraepithelial neoplasia to PDAC [27].

Taking all of this into account, we decided to use SCs derived from tumors of PC patients, confirm their stromal identity by means of mRNA and protein expression of markers such as vimentin and smooth muscle actin (α-SMA). We used 2D co-culture of patient-derived SCs with Capan-2, PDAC cell line of epithelial-like phenotype. 2D co-cultures provided us with results on interpatient SC variability in active compression of CCs. Further on, we employed the homotypic and heterotypic spheroids as 3D models without an addition of ECM. We observed pronounced CC signature based on the mesenchymal or epithelial cell phenotype, that was less dependent on the patient-derived SCs. ECM stiffness is a central driver of PDAC progression, aggressiveness and therapeutic resistance. Thus, we were interested in measuring the stiffness of generated spheroids. We utilized atomic force microscopy (AFM) to measure the Young’s modulus of spheroids after short (2 days) and prolonged (10 days) cultivation. Additionally, we examined the migration and invasion pattern of CC and SC spheroids within the collagen matrix.

## Material and methods

### Cancer cell lines

The human pancreatic CC lines PANC-1 and MIA PaCa-2 (mesenchymal-like phenotype) and Capan-2 (epithelial-like phenotype) were a kind gift of Dr. Karel Souček (Department of Cytokinetics, Institute of Biophysics of the Czech Academy of Sciences, Brno, Czech Republic). All the cell lines were cultured using Dulbecco’s Modified Eagle Medium (DMEM) high glucose w/ L-glutamine w/ sodium pyruvate (Biosera, LM-D1111), supplemented with 10% fetal bovine serum (FBS; Biosera, FB-1280), 1% non-essential amino acids (Biosera, XC-E1154) and 1% penicillin-streptomycin (Biosera, XC-A4122). For all cells, medium was changed every 2-3 days.

### Establishment of primary cell cultures from resected tumors

Patients were diagnosed with PC at the Surgery Clinic, University Hospital Brno, Faculty of Medicine, Masaryk University, Brno, Czech Republic. The fresh tissue was obtained from the patients undergoing surgical resection of the PC prior chemotherapy. This study was reviewed and approved by the Ethics Boards of the Faculty of Medicine, Masaryk University (Approval No. 53/2022) and the University Hospital Brno (145/2022). Written informed consent was obtained prior to the acquisition of specimens from all patients. Collected tissue was taken for routine histopathological analysis at the Department of Pathology (University Hospital Brno, Masaryk University) and for derivation of primary cells. PC-derived SCs were obtained using the outgrowth method. The resected tissue was cut into smaller pieces with the scalpel and placed in 6 cm Petri dish (PD6; TPP, 93060) with 5 ml of medium. The medium composition was the same as for the CCs (as described above). The appearance of outgrowing cells was observed in next few days. The tissue pieces were removed; the adherent cells were trypsinized and further propagated for cryopreservation and experimentation. The medium was changed every 2-3 days. SCs derived from 3 PC patients (P72, P84, P100) were used in this study. Detailed patient information is given in Table 1. SCs were passaged at ratio 1:3 or 1:2 when reaching 90% confluency and were used for experiments while showing the proliferation under standard culture conditions with the passage 12 as the highest used.

**Table 1.** Patient diagnostic information.

| **Patient ID** | **Diagnosis** | **Age at Surgery (Years)** | **Sex** | **Surgical Procedure** | **Grade** | **Resection Status** | **Location** | **Size (mm)** | **Background Pathology** |
|---|---|---|---|---|---|---|---|---|---|
| PIN 062 | Islet cell carcinoma (ICC) | 66.1 | M | Whipple’s | Moderately differentiated | - | - | 15 | - |
| PIN 065 | Invasive ductal adenocarcinoma (PDAC) | 77.4 | F | Whipple’s | Moderately differentiated | - | - | 50 | - |
| PIN 080 | Invasive adenocarcinoma | 70.6 | M | Whipple’s | Moderately differentiated | - | - | 8 | - |
| PIN 082 | Intraductal papillary mucinous neoplasm (IPMN) | 63.8 | M | Total Pancreatectomy Incl Spleen | Low- and high-grade dysplasia | - | - | 60 | - |

**Table 2.** Patient survival and treatment information.

| **Patient ID** | **Diagnosis** | **Time to Last F/U (Years)** | **Status at Last F/U** | **Neo Adjuvant Treatment** | **Adjuvant Treatment** |
|---|---|---|---|---|---|
| PIN 062 | ICC | 3.7 | Alive | None | Gem |
| PIN 065 | PDAC | 1.0 | Deceased | None | Adj radiation, no adj chemo |
| PIN 080 | PDAC | 0.8 | Alive | None | Gem |
| PIN 082 | IPMN | 3.6 | Alive | None | No adj chemo |

### 2D co-cultures, immunofluorescent staining and confocal microscopy

For 2D co-culture experiments, cells were seeded in Greiner CELLSTAR 96 well plates (Greiner, 655090). Capan-2 CCs and patient tumor-derived SCs were seeded in ratio 30% CCs (4.5 × 10^3^ cells/cm^2^) and 70% SCs (10.5 × 10^3^ cells/cm^2^). After 7 days, cells were washed with 1× Phosphate-Buffered Saline (PBS), fixed with 4% paraformaldehyde (PFA) for 15 min at room temperature (RT). After washing with 1× PBS, cells were permeabilized with 0.1% Triton X-100 (Sigma) in 1× PBS for 10 min at RT. Subsequently, the samples were blocked with 3% bovine serum albumin (BSA) for 2 h at RT. The samples were immunostained with primary antibodies anti-cytokeratin 19 (CK19, abcam, ab9221; 1:500) and anti-vimentin (abcam, ab92547; 1:500) in 3% BSA in 1× PBS at 4 °C overnight, followed by incubation with secondary antibodies conjugated with Alexa Fluor 488 (Invitrogen, A11001; 1:1000) and Alexa Fluor 568 (Invitrogen, A11011; 1:1000), while nuclei were counterstained with DAPI (1 μg/ml) in 3% BSA in 1× PBS for 1 h at RT. Samples were washed with 1× PBS and taken to the confocal microscope (Zeiss LSM 700). Using 10× objective, tiled 3 × 3 images were acquired. Maximum Intensity Projection images were generated using Zen Black software (Carl Zeiss).

### Spheroid formation and analysis

Homotypic and heterotypic spheroids were made in agarose microwells casted in silicone molds (3D Petri Dishes, Microtissues, 24-35) according to the manufacturer’s instructions. Briefly, 35-microwell molds were made of 2% (w/v) agarose (ITW Reagents, A8963) dissolved in 1x PBS. After the agarose solidified, the molds were placed in the wells of 24-well plate (24WP; TPP, 92024) in basal medium (DMEM high glucose w/ L-glutamine w/ sodium pyruvate) for equilibration of molds. The cells were seed in a final 500 cells/spheroid. The cell ratio in the spheroids ranged from 100% CCs or SCs (homotypic spheroids) to 4:1, 1:1 and 1:4 (CCs:SCs; heterotypic spheroids). The same medium composition as for the 2D cell cultures was used, 1 ml of medium per well in 24WP. Medium was changed every 2-3 days. Bright field images of spheroids were acquired at several time points (days 1, 4, 7 and 10) with 4x objective using Leica microscope equipped with Leica DFC295 camera. The masked images of spheroids were prepared and spheroid’s parameters area and circularity were analyzed using ImageJ.

### Quantitative polymerase chain reaction (qPCR)

Samples for quantitative PCR (qPCR) analysis were lysed in RNA blue (Top-Bio) and total RNA was isolated according to manufacturer’s instructions. 1 μg of total RNA was used for reverse transcription with High-Capacity cDNA Reverse Transcription Kit (Applied Biosystems, 4368814). qPCR was performed using qPCR 2x SYBR Master Mix (Top-Bio, P553) and specific forward and reverse primers in the final concentration of 0.25 µM. The list of used primers is given in the Table S1. Reactions were run at 95 °C for 10 min, followed by 45 cycles at 95 °C for 10 s, 60 °C for 10 s and 72 °C for 10 s on LightCycler 480 II (Roche). Expression levels of genes were normalized to the housekeeping gene GAPDH. Relative gene expression was calculated by the 2^−ΔCt^ method. The experiments were performed at least in triplicate.

### Histological analysis

Paraffin embedded, 5 µm thick spheroid sections, were evaluated using hematoxylin and eosin (H&E) and Masson’s trichrome staining. The bright field images were acquired on Leica DM5000 B microscope equipped with a Leica DFC480 camera.

### Atomic force microscopy

The mechanical properties of single cells (2D) and spheroids (3D) were characterized by atomic force microscopy (AFM). Measurements were performed on two systems: a JPK NanoWizard 3 (Bruker-JPK, Germany) mounted on an inverted Olympus IX81 microscope (Olympus, Japan), and a JPK NanoWizard 4 (Bruker-JPK, Germany) mounted on an inverted Leica DMi8 microscope (Leica, Germany). Samples were measured in TPP dishes (TPP, 93040). Before each experiment, the laser reflection sum was maximized, and the laser detector was centered. Cantilever sensitivity and stiffness were then calculated via a contact-free method in Bruker-JPK software. AFM measurements were done using BioT-TL (Nanosensors, Switzerland) cantilevers with adhered melamine spheres (diameter 5.78 µm; microParticles GmbH, Germany). Alternatively, SAA-SPH-5UM cantilevers (Bruker, USA) were used. To validate that the two probe types give consistent results, selected samples were re-measured with both. Force maps were acquired with a setpoint of 1–1.5 nN, a Z-length of 10 µm, and an approach speed of 10 µm/s. Single cells were typically mapped onto a 64 × 64-point grid, covering as many cells as possible within the field of view [100 × 100 µm²]. Spheroids were mapped on a 10 × 10 grid, with the scan area adapted to the size of each spheroid. Force-distance curves were analyzed in AtomicJ [28]. Young’s modulus was calculated by fitting the JKR model to the retraction curves, assuming a Poisson’s ratio of 0.5.

### Collagen invasion assay

2-day-old spheroids were stained with fluorescent probe CellTracker Red CMTPX (Invitrogen, C34552, final concentration 1 µM), embedded in type I collagen (Sigma-Aldrich, C3867) at 2.9–3.2 mg/ml and supplemented with full medium. Images were acquired every 24 h for up to 72 h and the data were quantified according to the published protocol [29]. Spheroid invasion was evaluated using the parameters: Number of Migrated Objects/Mask Perimeter and Mean Distance of Migrated Objects.

### Statistical analysis

Statistical analyses were performed using either GraphPad Prism version 5.0 or R version 4.3.1. qPCR data are presented as mean + SEM. In the case of AFM, data are shown as Tukey-style boxplots with median, box representing the interquartile range (IQR), the whiskers extending to 1.5× IQR, and points outside this range representing outliers. Mann Whitney test was used for statistical analysis between two groups. Kruskal-Wallis test with Dunn’s multiple comparison test in the case of multiple groups was used. Collagen invasion data were analyzed using one-way ANOVA. * p < 0.05, ** p < 0.01, *** p < 0.001, **** p < 0.0001.

## Results

### Derivation and characterization of patient tumor-derived primary cells

Integrated clinical-biological platform (PANCORD: Pancreatic Cancer Outcomes and Experimental Research Database) based on Research Electronic Data Capture (REDCap) system with a pilot biobank of pancreatic cancer tumor-derived primary cells was used [30]. From the biobank, we chose primary cells derived from three patients, two of them diagnosed with PDAC (patients P72 and P84) and one with PASC subtype (P100). Detailed clinical data related to these patients are given in Table 1. The primary cells were derived from the resected tumor tissue using outgrowth method (Fig. 1A). Histopathological data showed the differences between the patients. In the case of patient P72, tumor composed of tubulocribriform adenocarcinoma structures with moderate cytonuclear atypia. Desmoplastic stroma was minor, focally more prominent with a mixed inflammatory infiltrate; tumor structures predominated over the stroma. Perineural invasion was present (Fig. 1B and S1). For the patient P84, tumor composed of tubular adenocarcinoma structures; tumor cells exhibited minimal to mild cytonuclear atypia. Abundant desmoplastic stroma predominated over the tumor. Perineural invasion was present (Fig. 1B and S1). Tumor of the patient P100 composed predominantly of solid-trabecular structures of atypical epithelial cells with squamous differentiation and single-cell keratinization, accompanied by a glandular component with tubulocribriform architecture and evident mucin production. Desmoplastic stroma was present in variable amounts; tumor structures predominated over the stroma. Perineural invasion was present (Fig. 1B and S1). For all three patients, the tumor-derived primary cells showed myofibroblast-like morphology (Fig. 1B) and similar proliferation capacity, as shown at mRNA level by the expression of proliferation marker *MKI67* (Fig. 1C). To confirm their mesenchymal phenotype, we performed a qPCR for mesenchymal markers N-cadherin (*CDH2*), vimentin (*VIM*) and alpha-smooth muscle actin (*ACTA2*) (Fig. 1C). We confirmed vimentin expression on protein level with immunostaining and development of α-SMA-positive stress fibers (Fig. 1D). We observed a differential expression of ECM components collagen I (*COL1A1*) and fibronectin (*FN1*) on mRNA level, with their most pronounced expression in P84 cells (Fig. 1C).

**Figure 1:**
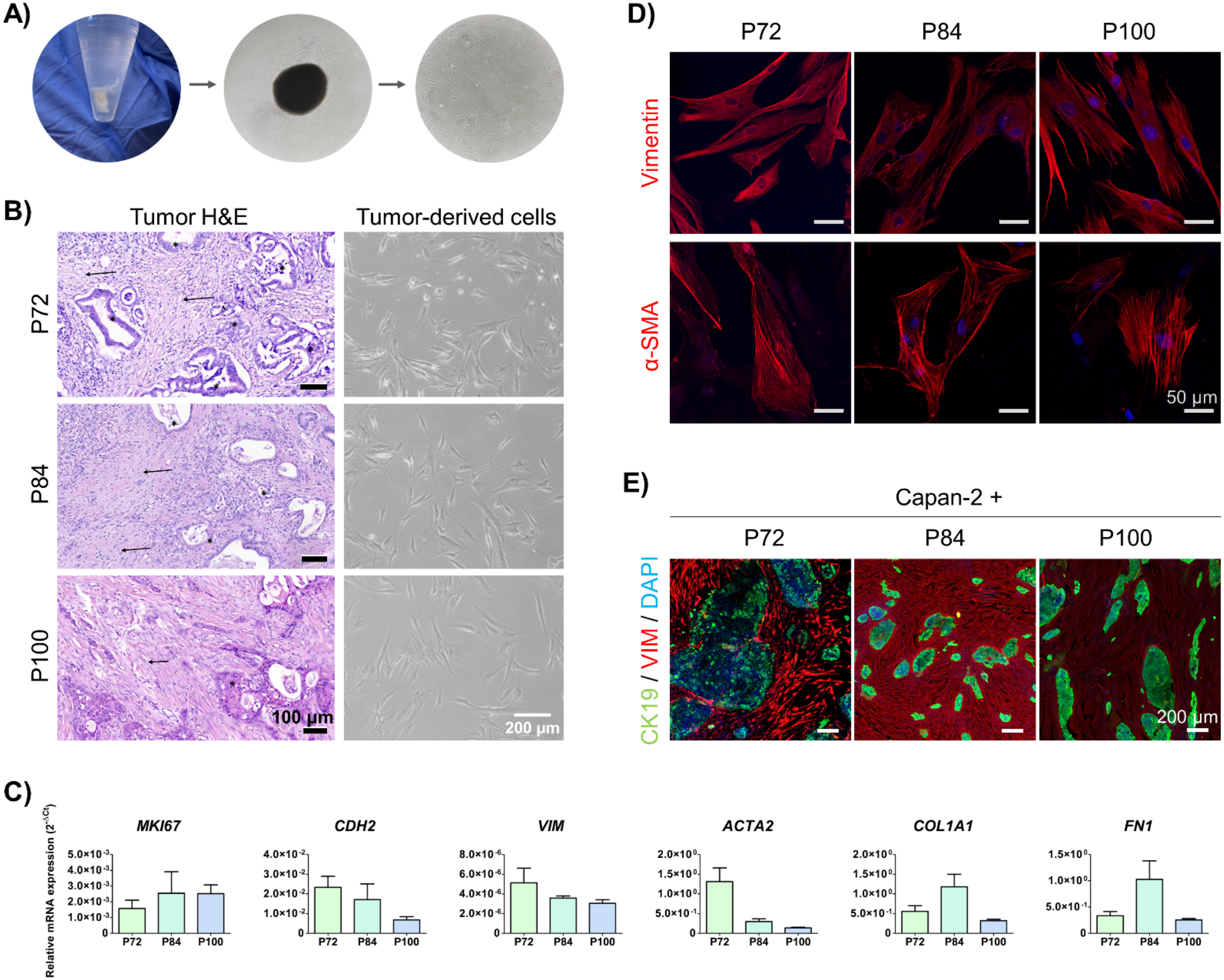
Derivation and characterization of PDAC and PASC patient tumor-derived stromal cells. **(A)** Schematics of outgrowth method for derivation of adherent primary cell cultures from resected tumors. **(B)** On the left, histopathological hematoxylin and eosin (H&E) staining of sections of paraffin-embedded tumors of PDAC patients (P72, P84) and PASC patient (P100). Star (*): tumor structures; arrow: desmoplastic stroma. Scale bars are 100 µm. On the right, bright-field images of corresponding tumor-derived cells. Scale bar is 200 µm. **(C)** Relative mRNA expression of proliferation marker *MKI67*, stromal cell markers N-cadherin (*CDH2*), vimentin (*VIM*), activated myofibroblast marker α-smooth muscle actin (*ACTA2*) and ECM components collagen I (*COL1A1*) and fibronectin (*FN1*) in the patient-derived primary cells (P72, N = 5; P84, N = 3; P100, N = 4). Data are presented as mean + SEM. **(D)** Immunofluorescent staining of patient-derived primary cells for vimentin, α-smooth muscle actin (α-SMA) and nuclei (DAPI, blue). Scale bar is 50 µm. **(E)** Immunofluorescent staining of 2D co-cultures of Capan-2 cancer cells with patient-derived primary cells after 7 days. Samples were stained for cytokeratin 19 (CK19, green) and vimentin (VIM, red). Nuclei were stained with DAPI (bule). Scale bar is 200 µm.

### Interactions of patient-derived stromal cells with Capan-2 cancer cells in 2D co-culture

As observed differences in the expression levels of some of the analyzed makers in patient-derived SCs may influence also their interactions with CCs, we performed a 2D co-culture of patient-derived primary cells with Capan-2, PDAC cell line with epithelial-like phenotype. There were the clear differences in capability of SCs to restrict the CC expansion in 2D setup, with P84 cells keeping the CCs in the form of smallest groups/islands comparing to other two SC lines (Fig. 1E). Specific grouping of the Capan-2 and SCs, and their morphology in 2D co-cultures, was confirmed upon the immunofluorescent staining of cytoskeletal marker F-actin (Fig. S2).

### Heterotypic spheroids of patient tumor-derived stromal cells and epithelial-like cancer cells

With potential of primary SCs to limit the expansion of Capan-2 cells in 2D, we asked how those cells would interact with each other under 3D conditions. The 3D spheroids were formed using the agarose microwell molds and 500 cells per spheroid. Homotypic spheroids of Capan-2 and of SCs were used as controls while the heterotypic spheroids had different ratios of CCs and SCs, ranging from 4:1, 1:1 to 1:4 of CCs to SCs. The spheroids were cultured up to 10 days (Fig. 2A). Spheroids were formed under all tested conditions without pronounced differences between the heterotypic spheroids of Capan-2 and different patient SCs. During 10 days, there was not pronounced growth of spheroids as shown by the analyzed parameter area (Fig. 2B). However, decrease of circularity during 10 days of culture was mainly observed in Capan-2 homotypic spheroids and all tested heterotypic conditions while the homotypic SC spheroids of all three tested lines were more stable (Fig. 2C). This decrease in circularity is due to the single cells and cell debris formed around the compact spheroids during the prolonged cell culture, visible on the bright field images. When pipetted out of the agarose molds for subsequent analysis, spheroids kept the compact rounded shape that could be seen on the sections of the paraffin embedded spheroids (Fig. 2D and S3). On these sections we observed the characteristic lumens within the Capan-2-based spheroids that were absent in SC homotypic spheroids. As collagens are the main component of PDAC ECM, we performed a Masson’s trichrome staining of the paraffin-embedded spheroid sections. Collagen depositions were observed in all samples (Fig. 2D). Due to observed specific inner organization of the spheroids, we wanted to look into the distribution of CCs within the spheroids. Thus, we stained the Capan-2 cells with Vybrant DiO cell-labeling solution prior the spheroid formation. After 2 days of co-culture with patient tumor-derived SCs, the Capan-2 cells were present at different locations within the heterotypic spheroids (Fig. S4A,B). The similar random distribution of Capan-2 cells within the spheroids was confirmed after 10 days of culture when paraffin sections of heterotypic spheroids were stained for epithelial marker CK19 and mesenchymal marker vimentin (Fig. S4C).

**Figure 2:**
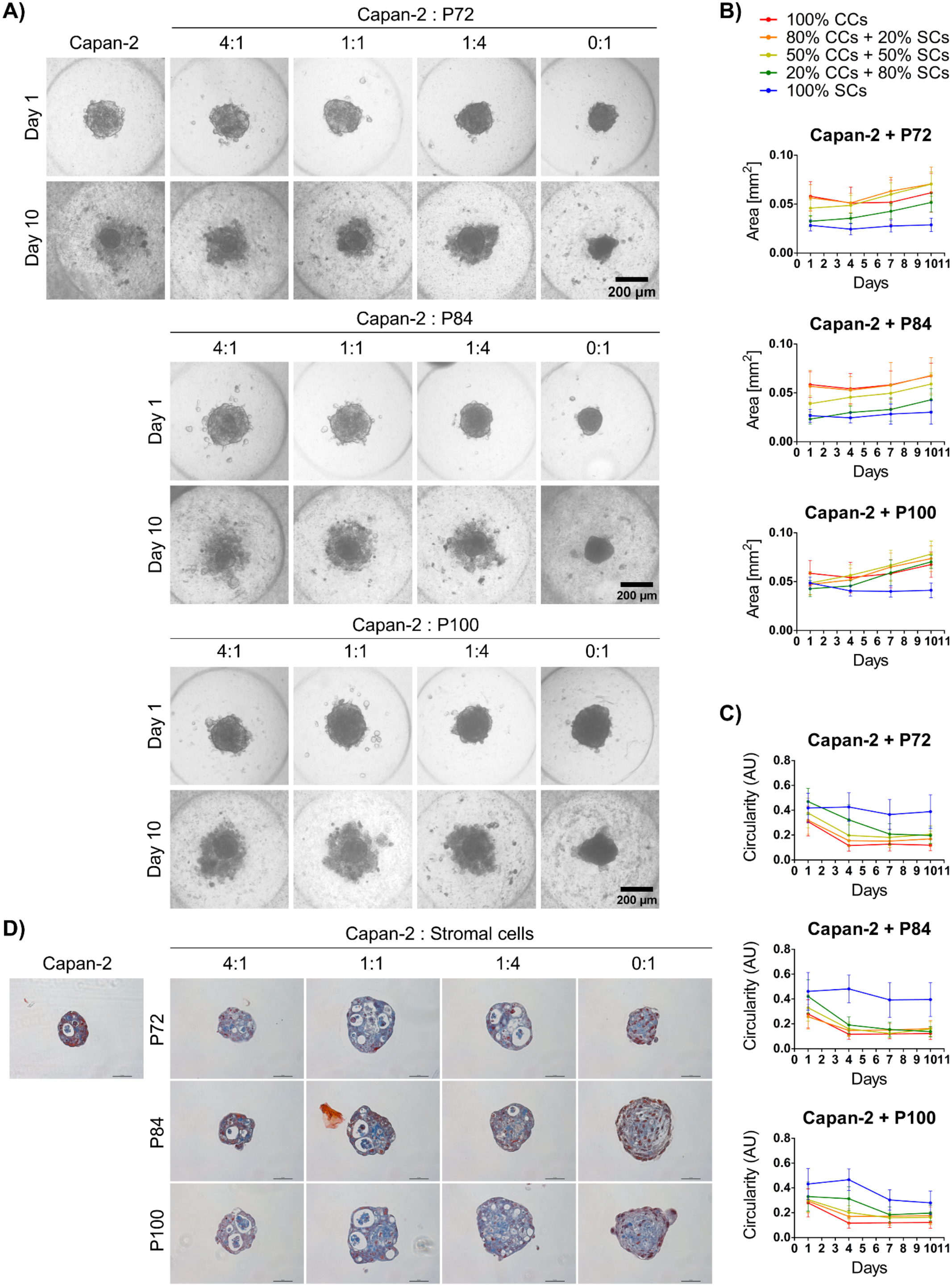
Spheroids of Capan-2 cell line with patient tumor-derived stromal cells. **(A)** Bright field images of homotypic spheroids of Capan-2 (cancer cells, CCs) and of patient tumor-derived stromal cells (SCs; P72, P84, P100) and their heterotypic spheroids with different ratio of cancer to stromal cells (4:1, 1:1, 1:4) at day 1 and day 10 of cell culture. **(B)** Area of spheroids during 10 days. **(C)** Spheroid circularity during 10 days. **(D)** Masson’s trichrome stain. Scale bar is 50 µm.

### Heterotypic spheroids of patient tumor-derived stromal cells and mesenchymal-like cancer cells

On the contrary to what we observed with Capan-2 cells, PANC-1 cell line, that is characterized by mesenchymal-like phenotype and higher invasiveness than Capan-2, showed higher proliferation in 3D environment than Capan-2 during 10 days of culture (Fig. 3A). This led to the increase of spheroid area of PANC-1 homotypic spheroids and of heterotypic spheroids with all three tested patient tumor-derived SCs (Fig. 3B). All heterotypic spheroids showed similar pattern of change of circularity during the cultivation period (Fig. 3C). On the contrary to compact Capan-2 spheroids, PANC-1 cells formed more cell aggregates than the firm spheroids. Due to loosen cell-cell interactions in these spheroids, they were more prone to disruption during the subsequent manipulations that can be seen on the sections of paraffin embedded PANC-1 homo and heterotypic spheroids (Fig. S5). The SCs formed the core in the heterotypic spheroids with PANC-1, while the periphery of the spheroids composed of highly proliferative PANC-1 cells. Although PANC-1 cells represented the major cellular compartment of heterotypic spheroids, collagen depositions were observed throughout the whole spheroid as shown by Masson’s trichrome staining (Fig. 3D). The inability of SCs to keep the highly proliferative CCs within the spheroid was confirmed using other PDAC cell line of mesenchymal-like phenotype, MIA PaCa-2 (Fig. S6A). MIA PaCa-2 heterotypic spheroids followed the similar trend in spheroid growth as PANC-1 spheroids as shown by increase in spheroid area during 10 days (Fig. S6B) without big changes in the spheroid circularity (Fig. S6C). Additionally, MIA PaCa-2 cells formed even more loosen cell-cell interactions than PANC-1 cells that caused complete disruption of MIA PaCa-2-based cellular aggregates.

**Figure 3:**
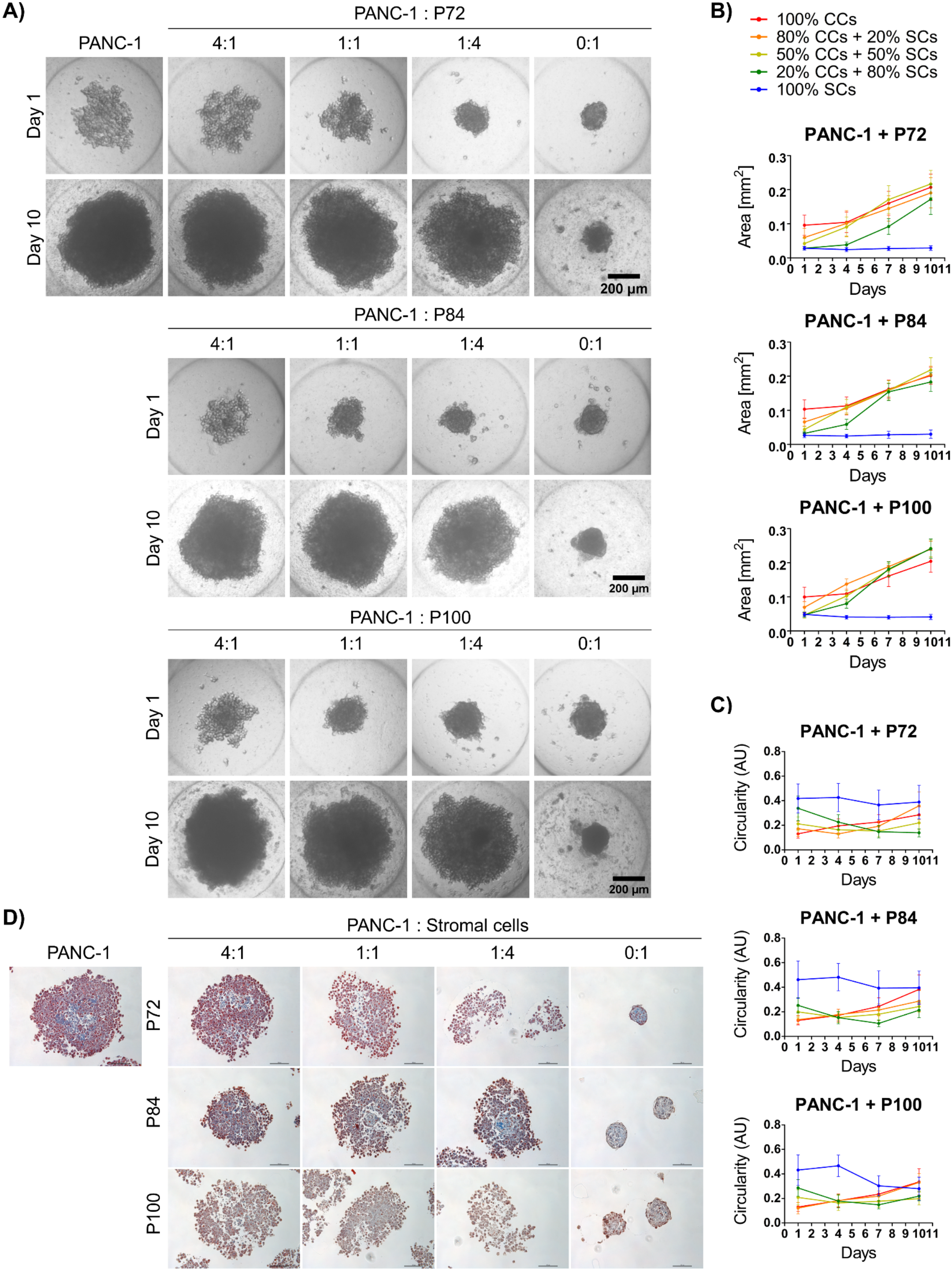
Spheroids of PANC-1 cell line with patient tumor-derived stromal cells. **(A)** Bright field images of homotypic spheroids of PANC-1 and of patient tumor-derived stromal cells (P72, P84, P100) and their heterotypic spheroids with different ratio of cancer to stromal cells (4:1, 1:1, 1:4) at day 1 and day 10 of cell culture. **(B)** Area of spheroids during 10 days. **(C)** Spheroid circularity during 10 days. **(D)** Masson’s trichrome stain. Scale bar is 100 µm.

### Cell stiffness as a differential marker between cancer and stromal cells

As tissue stiffness is a hallmark of PDAC, we examined this property in our *in vitro* 2D and 3D models. Using the atomic force microscope (AFM), we measured the stiffness of PDAC CCs and of patient-derived primary cells (Fig. 4A). The CCs of mesenchymal-like phenotype MIA PaCa-2 were significantly softer than PANC-1 and Capan-2 cells when seeded on the plastic surface of cell culture Petri dish (Fig. 4B). Although there was a trend in stiffness increase of Capan-2 cells compared to PANC-1, this was not significant. Under the same conditions, there was not a significant difference between three patient tumor-derived SCs (Fig. 4C). However, SCs were roughly 10-fold stiffer than CCs in 2D and showed greater regional stiffness diversity as indicated by the interquartile range.

**Figure 4:**
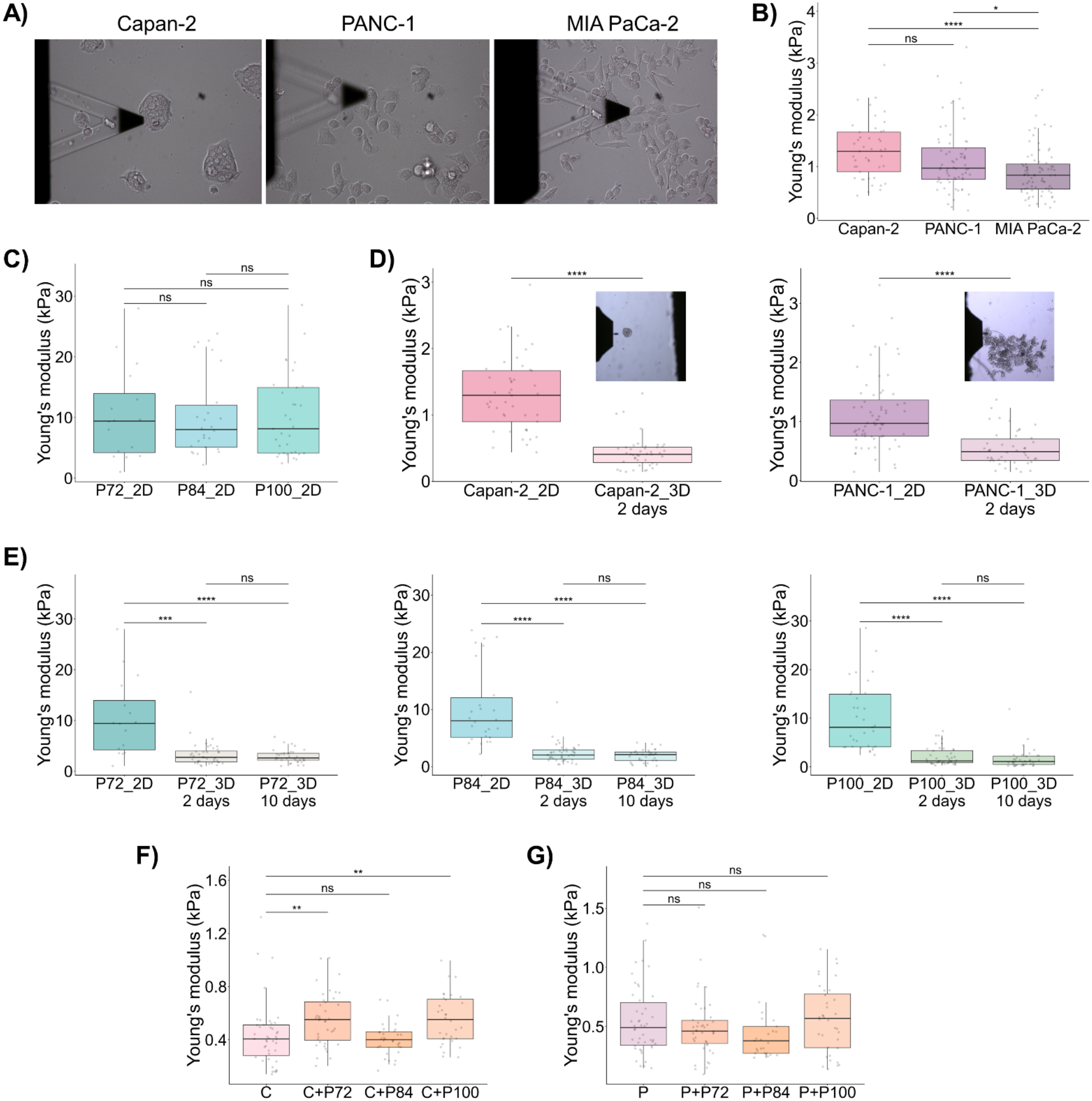
Stiffness of PDAC cancer and patient tumor-derived stromal cells in 2D and 3D. **(A)** Bright field images of cells of three PDAC cell lines (Capan-2, PANC-1, MIA PaCa-2) on the plastic Petri dish under the tip of AFM cantilever. **(B)** Box plots (Tukey-style boxplots with the median, IQR, whiskers (1.5 × IQR) and outliers) of Young’s moduli of cancer cells seeded on plastic Petri dish. Results show that the MIA PaCa-2 cells (n = 82) are significantly softer than the PANC-1 (n = 68) and Capan-2 (n = 45) cells (Kruskal-Wallis test with Dunn’s post-hoc test, * p < 0.05, **** p < 0.0001). **(C)** Box plots of Young’s moduli of patient tumor-derived stromal cells seeded on plastic Petri dish (2D). There was not a significant difference between P72 (n = 16), P84 (n = 26) and P100 (n = 33) cells (Kruskal-Wallis test with Dunn’s post-hoc test). **(D)** Young’s modulus of Capan-2 and PANC-1 cancer cells in 2D and 2-day-old spheroids. Mann-Whitney U test was used for statistical analysis; **** p < 0.0001. **(E)** Young’s modulus of stromal cells under 2D and 3D conditions. Spheroids (3D condition) were evaluated at 2 time points: at day 2 and day 10 of cultivation. **(F)** Young’s modulus of 2-day-old heterotypic spheroids of Capan-2 and stromal cells (C+P72, C+P84, C+P100; CCs and SCs were seeded at a 1:1 ratio). 2-day-old Capan-2 homotypic spheroids (C) served as control. Each of the heterotypic spheroids was compared to control and Mann Whitney test was used for statistical analysis. ** p < 0.01. **(G)** Young’s modulus of 2-day-old heterotypic spheroids of PANC-1 and stromal cells (P+P72, P+P84, P+P100; CCs and SCs were seeded at a 1:1 ratio). 2-day-old PANC-1 homotypic spheroids (P) were control. Each of the heterotypic spheroids was compared to control and Mann Whitney test was used for statistical analysis.

To answer the question of to what extent 3D conditions influence changes in cell stiffness, we measured the Young’s modulus of 2-day-old homotypic spheroids of CC lines Capan-2 and PANC-1. MIA PaCa-2 spheroids were completely disintegrated upon the pipetting; thus, we were not capable of proceeding with characterization of these “spheroids”. PANC-1 spheroids also were rather unstable and broken after the pipetting, forming just the cell aggregates, while Capan-2 spheroids stayed compact (Fig. 4D,E). In the case of both measured CC lines, the 3D structures were significantly softer than their 2D counterparts (Fig. 4D,E). The same trend of decrease in stiffness of spheroids compared to 2D conditions was observed for the patient tumor-derived SCs (Fig. 4F). We assumed that prolonged culture of SC spheroids might lead to accumulation of ECM proteins and subsequently increase of spheroid stiffness. Thus, we kept the SC spheroids in culture for 10 days. However, this did not lead to any significant change in spheroid stiffness (Fig. 4F). On the other hand, 2-day-old heterotypic spheroids of Capan-2 cells with P72 and P100 showed significant increase in stiffness comparing to Capan-2 homotypic spheroids of the same age while heterotypic spheroids with P84 patient cells did not show significant change in stiffness (Fig. 4G). PANC-1-based heterotypic spheroids were of the similar stiffness as PANC-1 homotypic spheroids (Fig. 4H).

### Invasion of cancer cells and stromal cells through a collagen matrix

Metastasis is the main characteristic of invasive tumors. About 50% of patients with PDAC already have distant metastasis at the time of diagnosis, with liver as the most common site of initial distant metastasis [31]. In PDAC, CCs are typically surrounded by the stiff collagen matrix, raising the question of how they enter the circulation. While there are data on the migration of CCs on plastic surfaces and invasion based on invasion assay, where the cells are allowed to transverse through Matrigel-coated membranes [8], we examined homotypic spheroids of CCs and of patient-derived SCs embedded in a 3D collagen matrix, as the collagen is the most abundant PDAC ECM component. We observed a different pattern of migration of CCs and SCs. While the CCs migrated as the single cells visible as dots in the matrix, SCs formed protrusion-like structures (Fig. 5A). The parameters, such as the number of the cells that migrated from the spheroid and the distance that they reached after 72 h, were analyzed with already published protocol (Fig. 5B) [29]. Based on the evaluated parameters, Capan-2 and PANC-1 cells showed opposite migratory behavior. Capan-2 almost not migrating into surrounding matrix and PANC-1 with the highest number of cells outside of spheroid (Fig. 5C). There was also observed difference in migration of SCs through the collagen matrix; P72 with the lowest number of migrated cells and P100 with the highest number, while P84 was in between (Fig. 5C). The same trend could be observed with the main distance that the cells reached from the spheroids (Fig. 5D).

**Figure 5:**
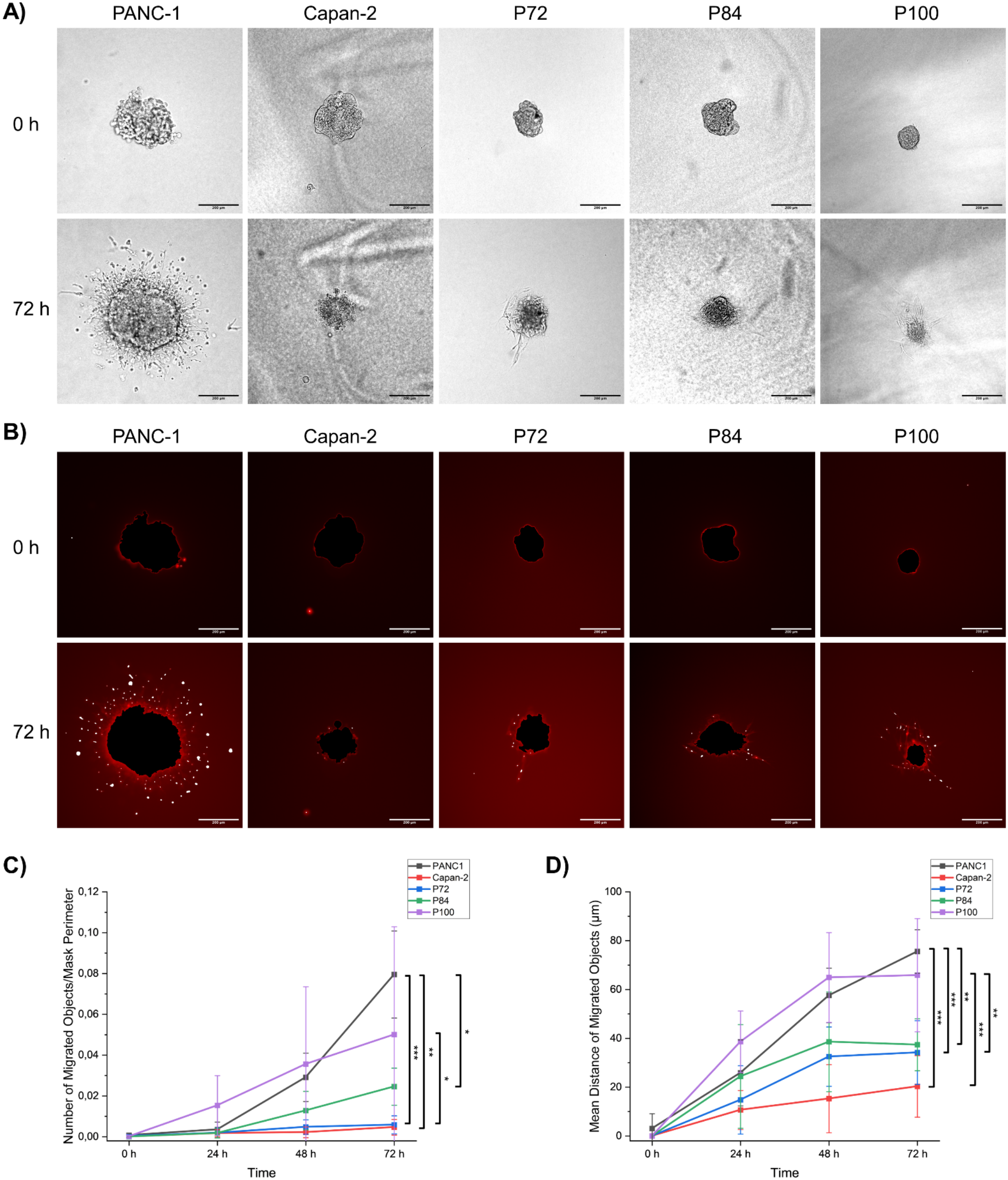
Collagen matrix invasion by the cells from homotypic spheroids of PDAC cancer cells and of patient-derived stromal cells. **(A)** Bright field images of spheroids of PDAC cancer cell lines PANC-1 and Capan-2 and of patient-derived stromal cells (P72, P84, P100) embedded into collagen hydrogels at start of the experiment (0 h) and at 72 hours. Scale bar is 200 µm. **(B)** Representative images of objects (white) detected outside the mask (black) in homotypic PANC-1 and Capan-2 spheroids, and in patient-derived stromal cell spheroids (P72, P84, P100). Scale bar is 200 µm. **(C)** Quantification of objects outside the mask normalized per unit length of the mask perimeter (Number of Migrated Objects/Mask Perimeter) at time points 0, 24, 48 and 72 h. **(D)** Mean Distance of Migrated Objects at time points 0, 24, 48 and 72 h. Data for each time point are presented as mean ± SD. Statistical analysis was done using one-way ANOVA; * p < 0.05, ** p < 0.01, *** p < 0.001.

## Discussion

We established 2D and 3D *in vitro* CC and SC co-culture models to determine how primary tumor-derived SCs from individual PC patients affect the biomechanical phenotype of these cultures. PC, with PDAC as its predominant form, is a disease with high biological heterogeneity that requires major advances in personalized medicine [5]. Thus, instead of commercially available PSCs [20–23], we used primary cell cultures derived from three patients in our pilot biobank. Primary tumors of these patients differed in the amount of cancer versus stroma: P72, tumor structures predominated over the stroma, P84 with dominant stromal compartment and P100 with variable amounts of desmoplastic stroma. Of note, P100 was diagnosed with PASC that tends to behave more aggressively than PDAC. Although there is a lack of specific markers for characterization of PDAC-associated fibroblast subtypes [32], primary cells from three patients had fibroblast-like morphology and expressed the overall accepted mesenchymal markers N-cadherin and vimentin, and developed α-SMA-positive stress fibers as the most commonly used molecular marker of differentiated myofibroblast [33]. However, these cells differed in the amount of mRNA transcripts for collagen and fibronectin, the main ECM components. P84 SCs, derived from the patient tumor that had stroma predominant over the tumor, had the highest expression of *COL1A1* and *FN1* and showed the greatest compression of Capan-2 cells in 2D co-cultures. By using the patient primary SCs, we increased the biological relevance of our model.

Due to inability of the 2D environment to fully recapitulate the complexity of tumor growth, we proceeded into utilization of 3D spheroid models. Homotypic spheroids of different PDAC cell lines were also characterized by others [34,35]. While mainly used plate format for spheroid formation is a 96-well plate with a well of about 6.4 mm in diameter [19,34,36–38], we used the smaller, MicroTissues 3D Petri Dish 24-35 agarose molds, where each micro-well has a nominal diameter of 800 μm. Using agarose molds increased spheroid yield while simplifying the workflow. Due to the size of the used micro-wells, we started with smaller spheroid size, 500 cells per spheroid, allowing us to track spheroid expansion over extended culture without disturbing the spheroids. Many of these earlier works used scaffold-based spheroid models, adding 0.24% methylcellulose [34,35], alginate-gelatin hydrogels [37], Matrigel [38], collagen [39]. As our goal was to investigate the ability of patient tumor-derived SCs to produce ECM in heterotypic spheroids, we did not use any externally added ECM. We showed that the SCs did not have the capacity to retain the highly proliferative mesenchymal-like CCs (PANC-1 and MIA PaCa-2) within the spheroids. Increase in the cell packing density of PANC-1 and MIA PaCa-2 spheroids could be overcome by adding ECM, though this approach requires careful optimization when using the spheroid models for drug testing. We observed characteristic compartmentalization within the Capan-2-based spheroids. Although, the more detailed analysis would be needed for better characterization. High cell debris observed around Capan-2 spheroids may result from the static culture conditions in our model. Incorporating dynamic fluid flow within a microfluid system could improve the model.

AFM was introduced as a technique that could allow researchers to distinguish between benign and metastatic cells based on their stiffness [40]. Overall, these data suggested a decrease in stiffness of CCs with increasing metastatic efficiency. We observed an approximately 10-fold difference in stiffness between PDAC cell lines and patient tumor-derived SCs. MIA PaCa-2 cells were significantly softer than PANC-1 cells that is in agreement with the data from Nguyen *et al.* [41]. Additionally, we showed that Capan-2 cells were the stiffest of the three tested cell lines. Invasiveness of these cells within the collagen matrix varied; PANC-1 showed the highest invasiveness, Capan-2 the lowest, and the SCs fell in between. This highlights the importance of both the matrix and the ability of cells to degrade it, rather than cell stiffness alone. In this field, there were already observed discrepancies that might come also from the methodological differences between the studies [6]. As the CC phenotype dominated heterotypic spheroid organization, Capan-2 and PANC-1 heterotypic spheroids differed in stiffness. CC-SC interactions increased stiffness in Capan-2-based heterotypic spheroids, whereas no significant change occurred in PANC-1-based heterotypic spheroids. Differences among Capan-2-based heterotypic spheroids reflected the donor source of patient-derived SCs, underscoring the need to capture patient-specific variability in *in vitro* models.

## Acknowledgments

The authors thank Karel Souček, PhD for kind gift of pancreatic cancer cell lines and for technical assistance to Katarína Marečková from the Department of Histology and Embryology, Faculty of Medicine, Masaryk University, and Martina Vodinská and Karolína Bršlicová from Central European Institute of Technology, Masaryk University. This work was supported by grant NU23-08-00241 from the Czech Health Research Council, by the Masaryk University (Grant No. MUNI/A/1835/2025) and by the CREATIC project funded by the European Union (Grant No. 101059788). Cellular Imaging Core Facility CELLIM of the Central European Institute of Technology, Masaryk University is acknowledged for expert technical support.

---

**Table S1:**
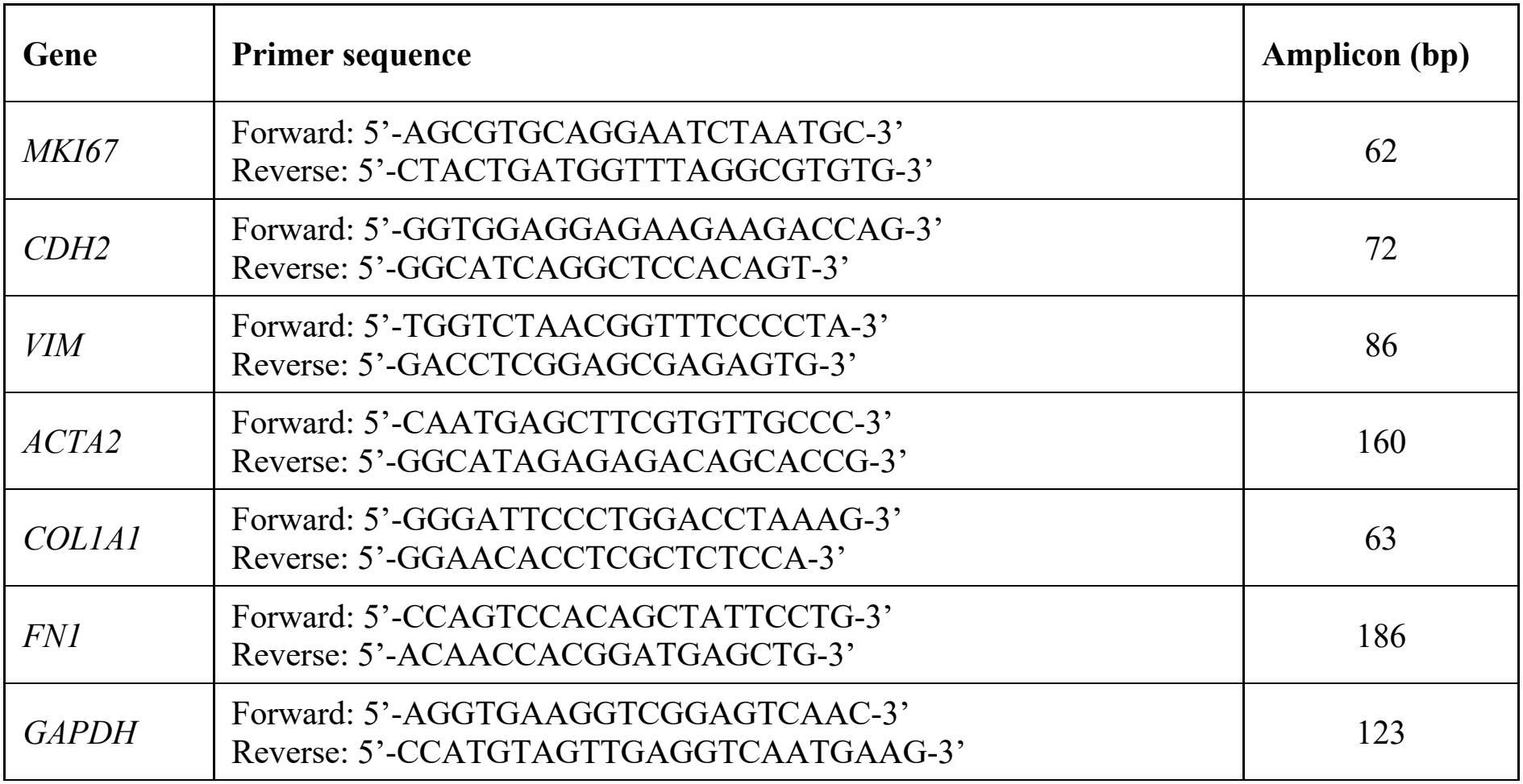
The sequences of primers used for qPCR.

## Notes

### Competing Interest Statement

The authors have declared no competing interest.

## References

[1] Stoffel EM, Brand RE, Goggins M. Pancreatic Cancer: Changing Epidemiology and New Approaches to Risk Assessment, Early Detection, and Prevention. Gastroenterology 2023;164:752–65. 10.1053/j.gastro.2023.02.012.

[2] Xiong Q, Zhang Z, Xu Y, Zhu Q. Pancreatic Adenosquamous Carcinoma: A Rare Pathological Subtype of Pancreatic Cancer. JCM 2022;11:7401. 10.3390/jcm11247401.

[3] Tonini V, Zanni M. Pancreatic cancer in 2025: Have we found a solution? World J Gastroenterol 2025;31:111433. 10.3748/wjg.v31.i43.111433.

[4] Siegel RL, Kratzer TB, Wagle NS, Sung H, Jemal A. Cancer statistics, 2026. CA Cancer J Clin 2026;76:e70043. 10.3322/caac.70043.

[5] Ohara Y, Liu H, Moreno P, Suzuki S, Hussain SP. Molecular, metabolic, and histological subtypes of pancreatic ductal adenocarcinoma and its tumor microenvironment: Insights into tumor heterogeneity and clinical implications. Pharmacology & Therapeutics 2026;277:108946. 10.1016/j.pharmthera.2025.108946.

[6] Deer EL, González-Hernández J, Coursen JD, Shea JE, Ngatia J, Scaife CL, et al. Phenotype and genotype of pancreatic cancer cell lines. Pancreas 2010;39:425–35. 10.1097/MPA.0b013e3181c15963.

[7] Shichi Y, Gomi F, Sasaki N, Nonaka K, Arai T, Ishiwata T. Epithelial and Mesenchymal Features of Pancreatic Ductal Adenocarcinoma Cell Lines in Two- and Three-Dimensional Cultures. J Pers Med 2022;12:746. 10.3390/jpm12050746.

[8] Minami F, Sasaki N, Shichi Y, Gomi F, Michishita M, Ohkusu-Tsukada K, et al. Morphofunctional analysis of human pancreatic cancer cell lines in 2- and 3-dimensional cultures. Sci Rep 2021;11:6775. 10.1038/s41598-021-86028-1.

[9] Liot S, Balas J, Aubert A, Prigent L, Mercier-Gouy P, Verrier B, et al. Stroma Involvement in Pancreatic Ductal Adenocarcinoma: An Overview Focusing on Extracellular Matrix Proteins. Front Immunol 2021;12:612271. 10.3389/fimmu.2021.612271.

[10] Bräutigam K, Skok K, Szymonski K, Rift CV, Karamitopoulou E. Tumor immune microenvironment in pancreatic ductal adenocarcinoma revisited - Exploring the “Space.” Cancer Lett 2025;622:217699. 10.1016/j.canlet.2025.217699.

[11] Carvalho TMA, Di Molfetta D, Greco MR, Koltai T, Alfarouk KO, Reshkin SJ, et al. Tumor Microenvironment Features and Chemoresistance in Pancreatic Ductal Adenocarcinoma: Insights into Targeting Physicochemical Barriers and Metabolism as Therapeutic Approaches. Cancers (Basel) 2021;13:6135. 10.3390/cancers13236135.

[12] Kocher HM, Basu B, Froeling FEM, Sarker D, Slater S, Carlin D, et al. Phase I clinical trial repurposing all-trans retinoic acid as a stromal targeting agent for pancreatic cancer. Nat Commun 2020;11:4841. 10.1038/s41467-020-18636-w.

[13] Chen Y, Kim J, Yang S, Wang H, Wu C-J, Sugimoto H, et al. Type I collagen deletion in αSMA+ myofibroblasts augments immune suppression and accelerates progression of pancreatic cancer. Cancer Cell 2021;39:548–565.e6. 10.1016/j.ccell.2021.02.007.

[14] Acimovic I, Gabrielová V, Martínková S, Eid M, Vlažný J, Moravčík P, et al. Ex-Vivo 3D Cellular Models of Pancreatic Ductal Adenocarcinoma: From Embryonic Development to Precision Oncology. Pancreas 2025;54:e57–71. 10.1097/MPA.0000000000002393.

[15] Lee JJ, Bernard V, Semaan A, Monberg ME, Huang J, Stephens BM, et al. Elucidation of Tumor-Stromal Heterogeneity and the Ligand-Receptor Interactome by Single-Cell Transcriptomics in Real-world Pancreatic Cancer Biopsies. Clin Cancer Res 2021;27:5912–21. 10.1158/1078-0432.CCR-20-3925.

[16] Wang W, Li H, Gong J, Liu Y. Identification of a fibroblast-derived gene signature reveals prognostic and therapeutic insights in pancreatic cancer. Clin Exp Med 2025;25:253. 10.1007/s10238-025-01801-0.

[17] Below CR, Kelly J, Brown A, Humphries JD, Hutton C, Xu J, et al. A microenvironment-inspired synthetic three-dimensional model for pancreatic ductal adenocarcinoma organoids. Nat Mater 2022;21:110–9. 10.1038/s41563-021-01085-1.

[18] Hilmi M, Delecourt F, Raffenne J, Bourega T, Dusetti N, Iovanna J, et al. Redefining phenotypic intratumor heterogeneity of pancreatic ductal adenocarcinoma: a bottom-up approach. J Pathol 2025;265:448–61. 10.1002/path.6398.

[19] Firuzi O, Che PP, El Hassouni B, Buijs M, Coppola S, Löhr M, et al. Role of c-MET Inhibitors in Overcoming Drug Resistance in Spheroid Models of Primary Human Pancreatic Cancer and Stellate Cells. Cancers 2019;11:638. 10.3390/cancers11050638.

[20] Li Y, Zhao Z, Lin C-Y, Liu Y, Staveley-OCarroll KF, Li G, et al. Silencing PCBP2 normalizes desmoplastic stroma and improves the antitumor activity of chemotherapy in pancreatic cancer. Theranostics 2021;11:2182–200. 10.7150/thno.53102.

[21] Kpeglo D, Hughes MDG, Dougan L, Haddrick M, Knowles MA, Evans SD, et al. Modeling the mechanical stiffness of pancreatic ductal adenocarcinoma. Matrix Biol Plus 2022;14:100109. 10.1016/j.mbplus.2022.100109.

[22] Giustarini G, Teng G, Pavesi A, Adriani G. Characterization of 3D heterocellular spheroids of pancreatic ductal adenocarcinoma for the study of cell interactions in the tumor immune microenvironment. Front Oncol 2023;13:1156769. 10.3389/fonc.2023.1156769.

[23] Norberg KJ, Liu X, Fernández Moro C, Strell C, Nania S, Blümel M, et al. A novel pancreatic tumour and stellate cell 3D co-culture spheroid model. BMC Cancer 2020;20:475. 10.1186/s12885-020-06867-5.

[24] Krieger TG, Le Blanc S, Jabs J, Ten FW, Ishaque N, Jechow K, et al. Single-cell analysis of patient-derived PDAC organoids reveals cell state heterogeneity and a conserved developmental hierarchy. Nat Commun 2021;12:5826. 10.1038/s41467-021-26059-4.

[25] Chen K, Ma Y, Zhong X, Lan J, Long D, Tian X, et al. Single-cell transcriptome profiling of primary tumors and paired organoids of pancreatobiliary cancer. Cancer Letters 2024;582:216586. 10.1016/j.canlet.2023.216586.

[26] Barbazan J, Pérez-González C, Gómez-González M, Dedenon M, Richon S, Latorre E, et al. Cancer-associated fibroblasts actively compress cancer cells and modulate mechanotransduction. Nat Commun 2023;14:6966. 10.1038/s41467-023-42382-4.

[27] Rice AJ, Cortes E, Lachowski D, Cheung BCH, Karim SA, Morton JP, et al. Matrix stiffness induces epithelial-mesenchymal transition and promotes chemoresistance in pancreatic cancer cells. Oncogenesis 2017;6:e352. 10.1038/oncsis.2017.54.

[28] Hermanowicz P, Sarna M, Burda K, Gabryś H. AtomicJ: An open source software for analysis of force curves. Review of Scientific Instruments 2014;85:063703. 10.1063/1.4881683.

[29] Přikryl M, Rousová A, Acimovic I, Vaňhara P, Jan L, Beneš P, et al. Cell Invasion Analysis of Tumor Spheroids Using 2D Image Data. ACS Meas Sci Au 2026;6:59–67. 10.1021/acsmeasuresciau.5c00121.

[30] Moravčík P, Weselá P, Kocandová V, Aćimović I, Hlavsa J, Procházka V, et al. Integrated clinical-bio logical infrastructure for precision oncology in pancreatic adenocarcinoma - experience with REDCap implementation in an academic setting. Klin Onkol 2025;38:464–71. 10.48095/ccko2025464.

[31] Park W, Chawla A, O’Reilly EM. Pancreatic Cancer: A Review. JAMA 2021;326:851. 10.1001/jama.2021.13027.

[32] Zhang T, Ren Y, Yang P, Wang J, Zhou H. Cancer-associated fibroblasts in pancreatic ductal adenocarcinoma. Cell Death Dis 2022;13:897. 10.1038/s41419-022-05351-1.

[33] Hinz B, Phan SH, Thannickal VJ, Galli A, Bochaton-Piallat M-L, Gabbiani G. The Myofibroblast. The American Journal of Pathology 2007;170:1807–16. 10.2353/ajpath.2007.070112.

[34] Longati P, Jia X, Eimer J, Wagman A, Witt M-R, Rehnmark S, et al. 3D pancreatic carcinoma spheroids induce a matrix-rich, chemoresistant phenotype offering a better model for drug testing. BMC Cancer 2013;13:95. 10.1186/1471-2407-13-95.

[35] Ware MJ, Colbert K, Keshishian V, Ho J, Corr SJ, Curley SA, et al. Generation of Homogenous Three-Dimensional Pancreatic Cancer Cell Spheroids Using an Improved Hanging Drop Technique. Tissue Eng Part C Methods 2016;22:312–21. 10.1089/ten.TEC.2015.0280.

[36] Durymanov M, Kroll C, Permyakova A, O’Neill E, Sulaiman R, Person M, et al. Subcutaneous Inoculation of 3D Pancreatic Cancer Spheroids Results in Development of Reproducible Stroma-Rich Tumors. Translational Oncology 2019;12:180–9. 10.1016/j.tranon.2018.10.003.

[37] Xie D, Jia S, Ping D, Wang D, Cao L. Scaffold-based three-dimensional cell model of pancreatic cancer is more suitable than scaffold-free three-dimensional cell model of pancreatic cancer for drug discovery. Cytotechnology 2022;74:657–67. 10.1007/s10616-022-00553-z.

[38] Pimpão C, Engrácia DM, Soveral G, Mendes F. Aquaporin-3 and aquaporin-5 impact the development of pancreatic ductal adenocarcinoma spheroids. FEBS Open Bio 2026;16:2123–40. 10.1002/2211-5463.70270.

[39] Hernández-Hatibi S, Borau C, Martínez-Bosch N, Navarro P, García-Aznar JM, Guerrero PE. Quantitative characterization of the 3D self-organization of PDAC tumor spheroids reveals cell type and matrix dependence through advanced microscopy analysis. APL Bioeng 2025;9:016116. 10.1063/5.0242490.

[40] Cross SE, Jin Y-S, Rao J, Gimzewski JK. Nanomechanical analysis of cells from cancer patients. Nat Nanotechnol 2007;2:780–3. 10.1038/nnano.2007.388.

[41] Nguyen AV, Nyberg KD, Scott MB, Welsh AM, Nguyen AH, Wu N, et al. Stiffness of pancreatic cancer cells is associated with increased invasive potential. Integr Biol (Camb) 2016;8:1232–45. 10.1039/c6ib00135a.

