## Supplementary Figures for "Human pancreatic cancer-derived stromal cells as a mechanical cause of tumor interpatient heterogeneity"

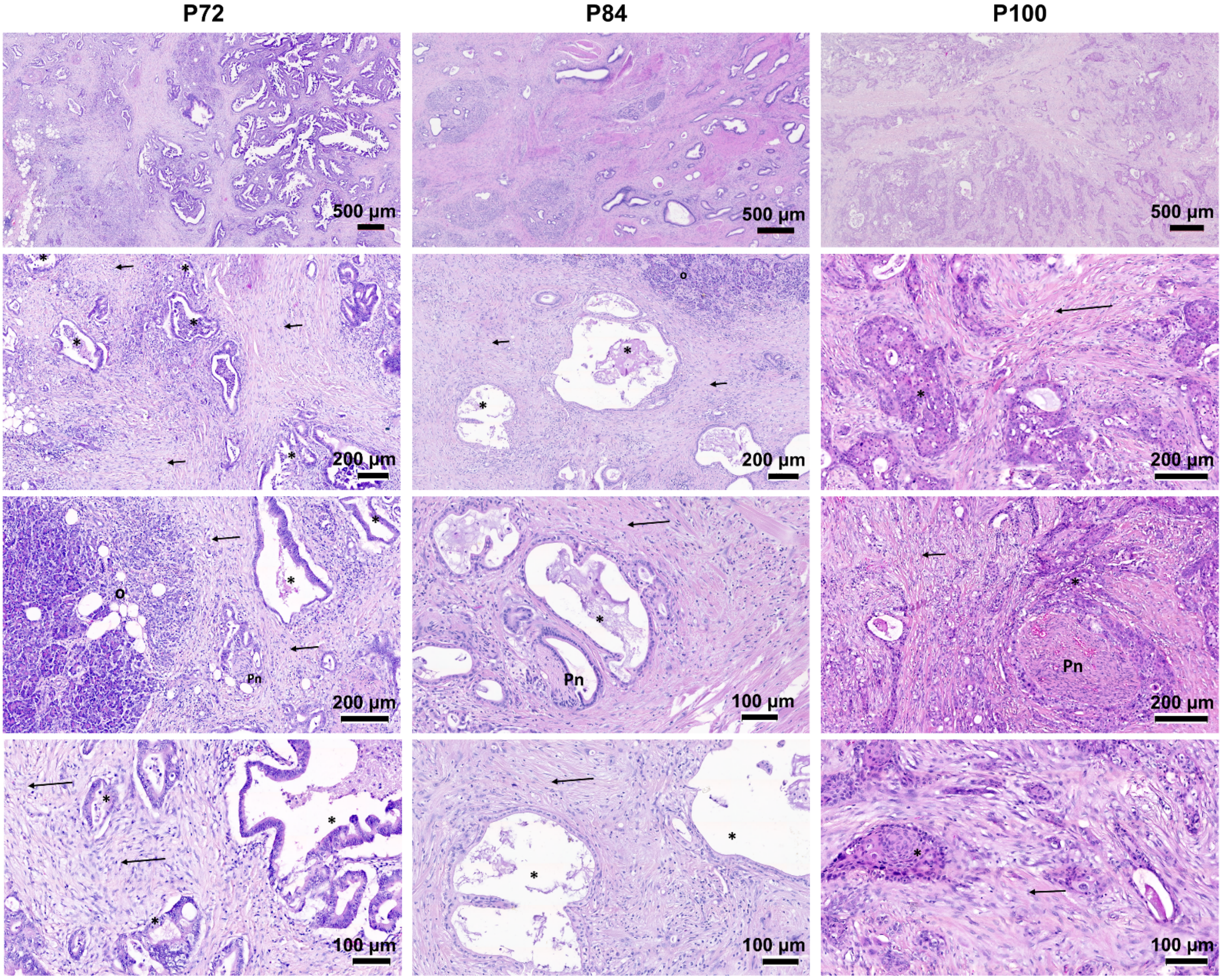


**Figure S1: Hematoxylin and eosin staining of primary tumors.** Primary tumors of PDAC patients (P72, P84) and PASC patient (P100). Star (*): tumor structures; arrow: desmoplastic stroma; Pn: perineural invasion; o: non-neoplastic pancreas.

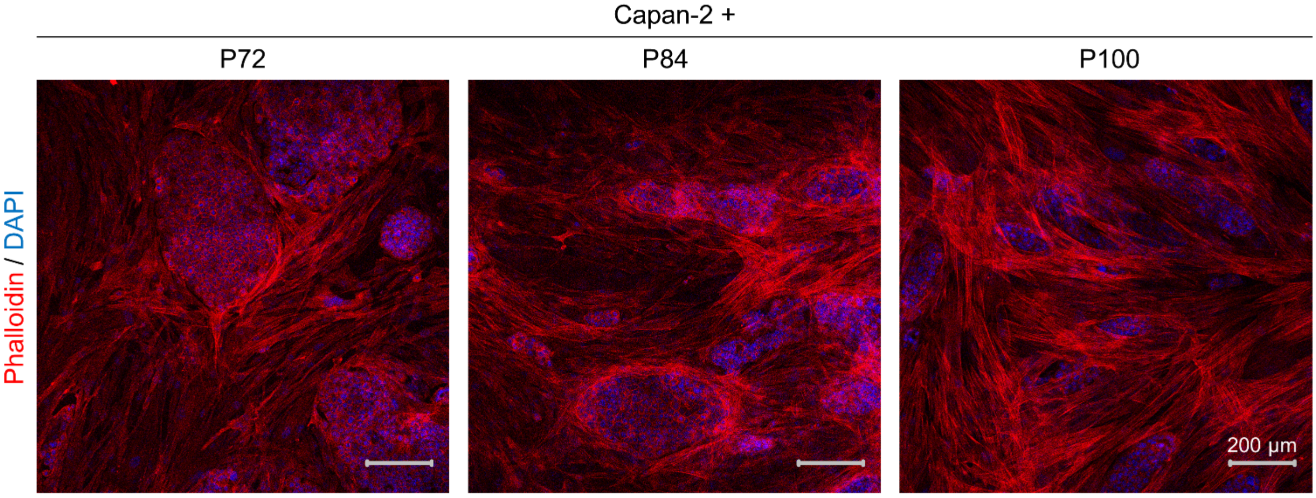


**Figure S2: Immunofluorescent staining of F-actin in 2D co-cultures.** The PDAC cancer cell line Capan-2 and patient tumor-derived primary cells (P72, P84, P100) were co-cultured in 2D for 7 days. The samples were stained with phalloidin (abcam, ab176759, 1:1000) showing the F-actin distribution (red) while nuclei were counterstained with DAPI (blue) and imaged using confocal microscope Zeiss LSM 700. Scale bar is 200 µm.

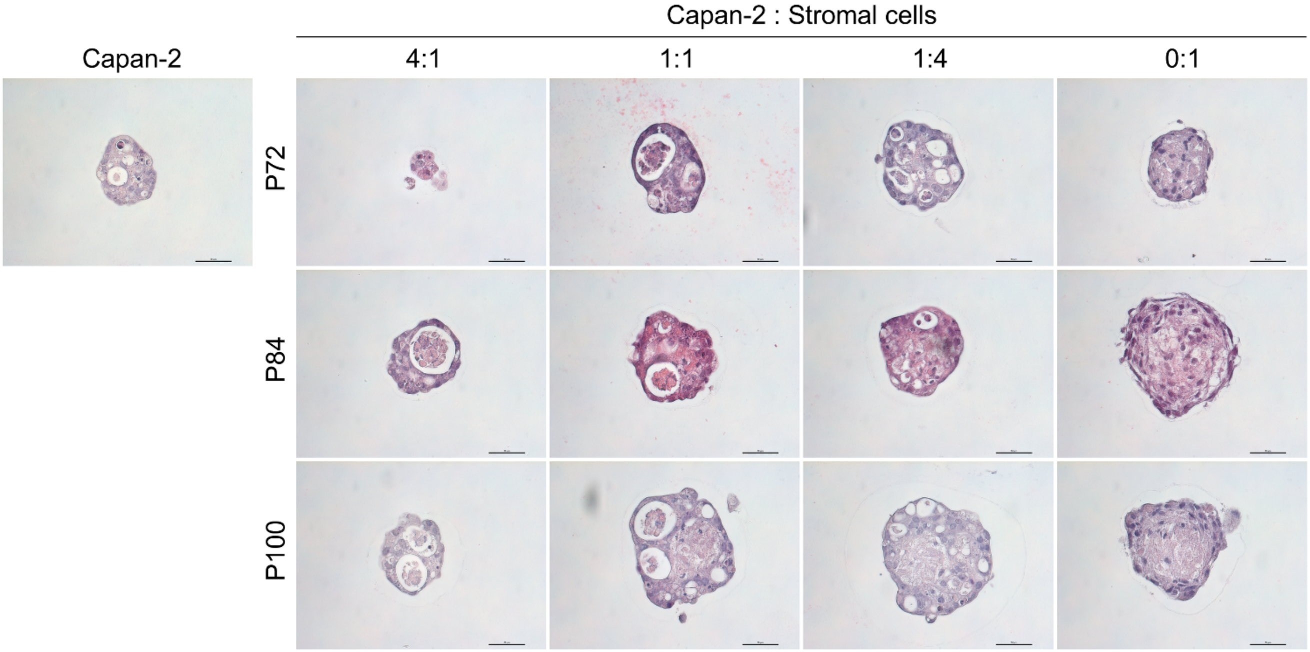



**Figure S3: Hematoxylin and eosin staining of homotypic and heterotypic spheroids of Capan-2 and 3 different patient tumor-derived SCs.** Capan-2 and SCs were seeded at ratio 1:0 (Capan-2 homotypic spheroids), 4:1, 1:1 and 1:4 (heterotypic spheroids), and 0:1 (SC homotypic spheroids). Scale bar is 50 µm.

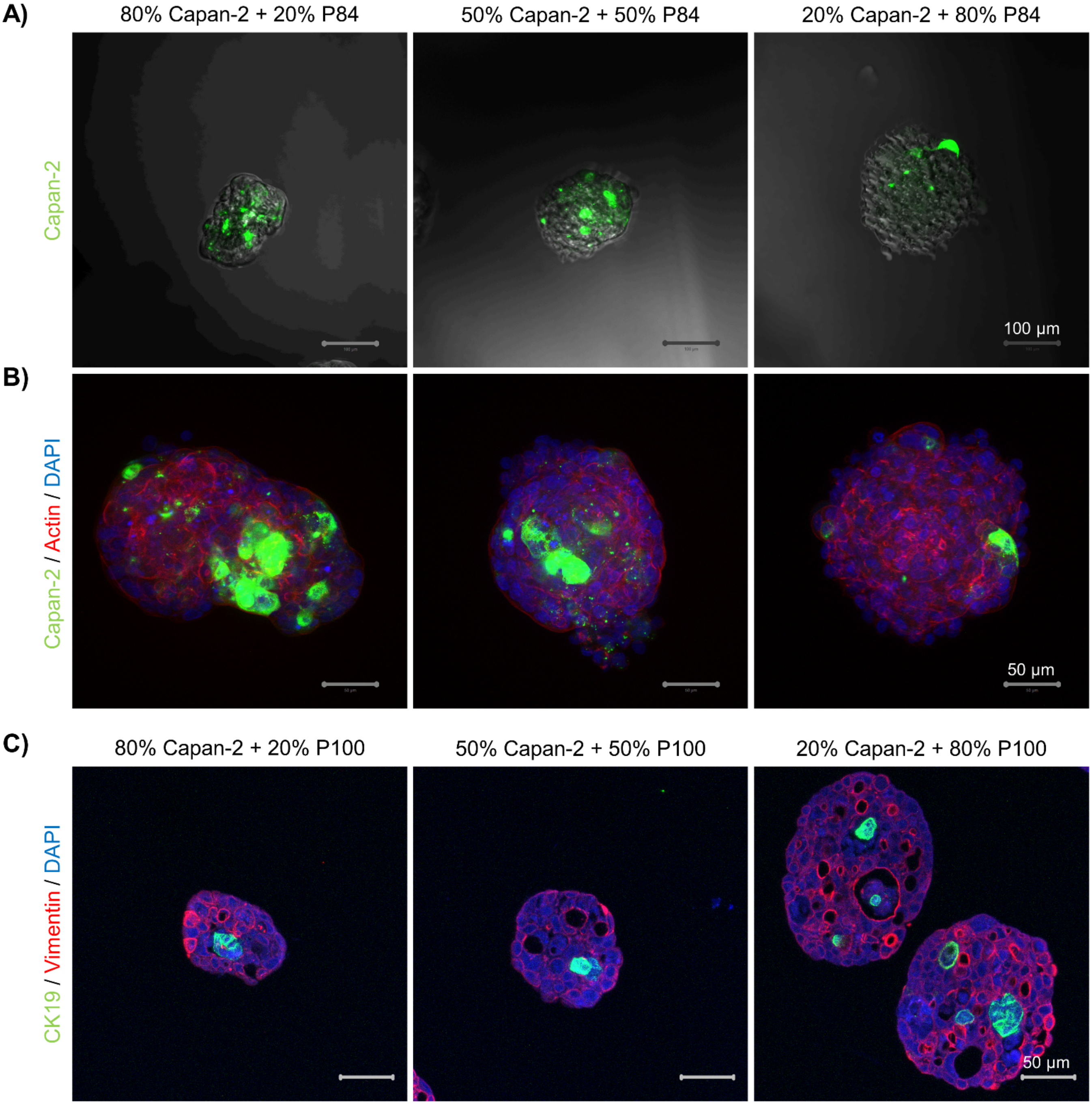



**Figure S4: Heterotypic spheroids of Capan-2 and patient tumor-derived stromal cells. (A)** Capan-2 and P84 heterotypic spheroids with different starting seeding cell ratios at day 2 of cell culture. Capan-2 cells were stained with Vybrant DiO cell-labeling solution (Invitrogen, V22886, 1:200; green) prior to spheroid formation. After the spheroids had been fixed with 4% paraformaldehyde (PFA) and immersed into 85% glycerol, bright filed images and overlapping the green signal were acquired on the confocal microscope Zeiss LSM 700. The images are maximum intensity projections of the z-stacks covering the whole spheroid. Scale bar is 100 µm. **(B)** The Capan-2 and P84 heterotypic spheroids as on (A) were stained with phalloidin (abcam, ab176759, 1:1000; red) and DAPI (blue). The spheroids were immersed into 85% glycerol and confocal images were acquired on the Zeiss LSM 700. The images are maximum intensity projections of the z-stacks covering the whole spheroid. Scale bar is 50 µm. **(C)** Capan-2 and P100 heterotypic spheroids at day 10 of cultivation were fixed in 4% PFA and embedded into paraffin. The 5 µm thick paraffin sections were immunostained for cytokeratin 19 (CK19, abcam, ab9221; 1:500) and vimentin (abcam, ab92547; 1:250).

Alexa fluor secondary antibodies were used for detection of primary antibodies while nuclei were counterstained with DAPI (blue). Scale bar is 50 µm.

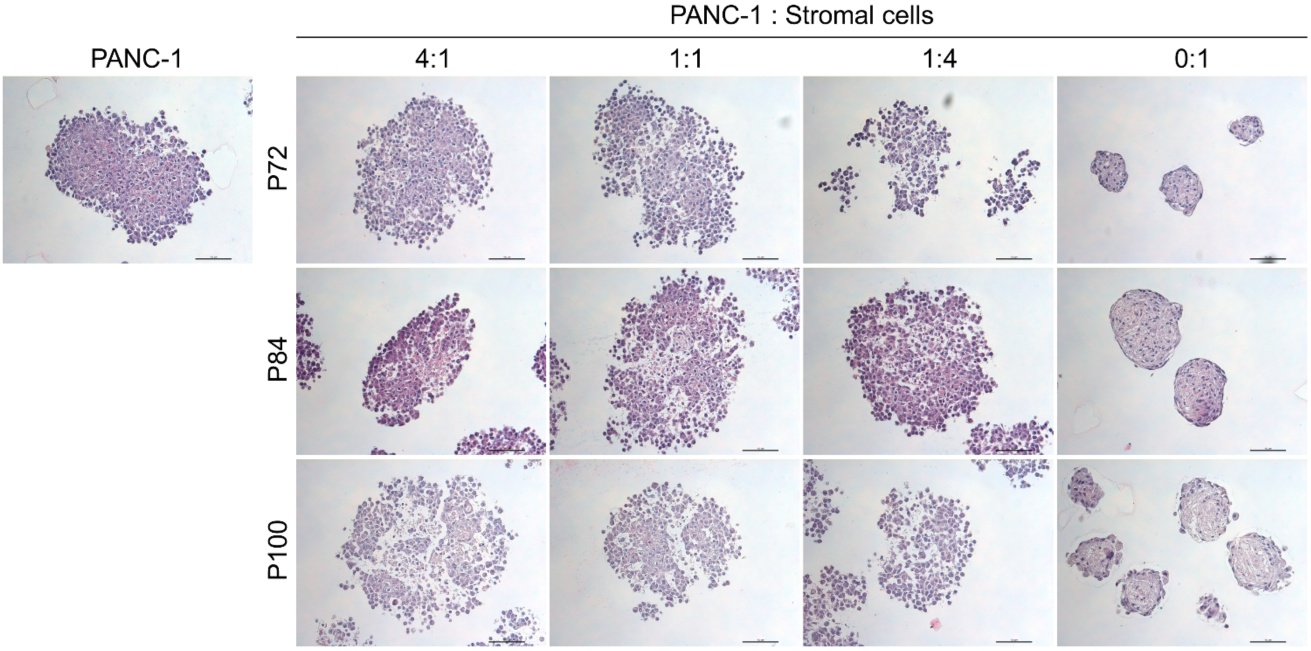


**Figure S5: Hematoxylin and eosin staining of homotypic and heterotypic spheroids of PANC-1 and 3 different patient tumor-derived primary cells.** PANC-1 and SCs were seeded at ratio 1:0 (PANC-1 homotypic spheroids), 4:1, 1:1 and 1:4 (heterotypic spheroids), and 0:1 (SC homotypic spheroids). Scale bar is 100 µm.

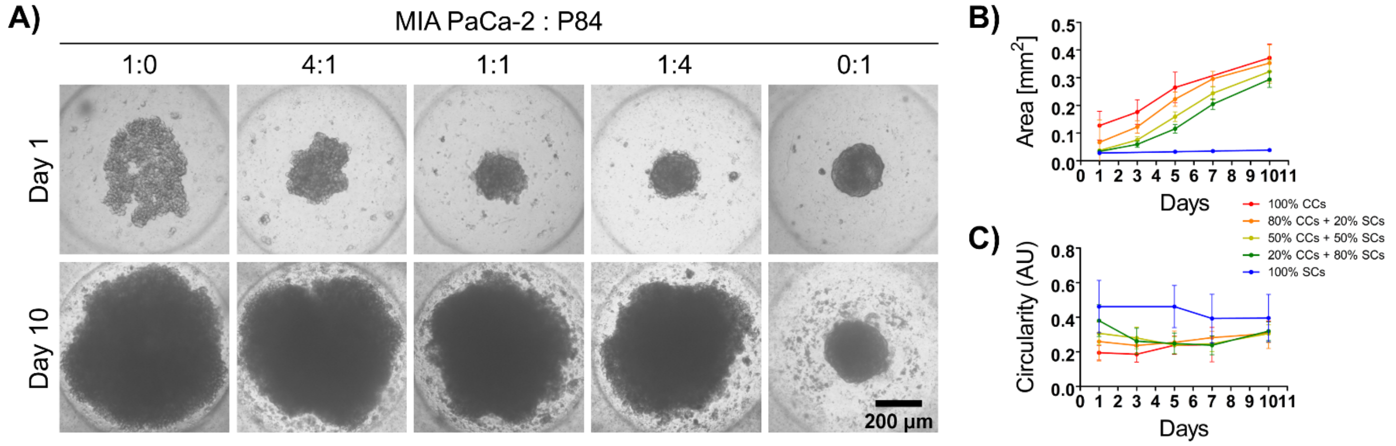


**Figure S6: Heterotypic spheroids of MIA PaCa-2 cancer cell line and patient tumor-derived stromal cells.** **(A)** Bright field images of homotypic (1:0 and 0:1) and heterotypic (4:1, 1:1, 1:4) spheroids of MIA PaCa-2, PDAC cancer cells (CCs) of mesenchymal-like phenotype, and stromal cells (SCs) derived from PDAC patient (P84) at day 1 and day 10 of culture in agarose multi-well molds. **(B)** Area of the spheroids during 10 days. **(C)** Circularity of spheroids during 10 days.
